# Hyperemic-Type Oxygenation Observed in Normal Skin versus Tumor with FLASH Radiotherapy

**DOI:** 10.64898/2026.12.02.770743

**Authors:** David I. Hunter, Xu Cao, Beverly Petusseau, Corbin Narita, Simin Belali, David J. Gladstone, Brian W. Pogue

## Abstract

**Objective:** Ultra-high dose rate (UHDR) radiotherapy induces a “FLASH effect” characterized by normal tissue sparing and unchanged tumoricidal effects. A significant area of investigation into the mechanism of FLASH sparing has focused on oxygen consumption, a phenomenon characterized by acute decreases in tissue oxygen tension immediately following UHDR deliveries. The present study evaluated post-irradiation reoxygenation trends immediately following the UHDR-induced drop in partial pressure of oxygen (pO_2_), documenting for the first time a difference in hyperemia between skin and a solid tumor.

**Approach:** Radiation-induced oxygen consumption events in normal (skin) and tumor (B16 murine melanoma) tissues were isolated through removal of slowly varying baselines in the background oxygenation patterns. The more rapid oxygen dynamics were then fitted to an empirical model. Transient recovery dynamics were fit to a functional form with a passive diffusion exponential added with an active damped oscillatory recovery component. For samples with toxicity scores, parameters were analyzed for correlation with normal tissue toxicity.

**Main results:** Normal tissue exhibited a clear overshoot in oxygen following irradiation, with the largest observed overshoot occurring between initial oxygen tensions of 10-17.5 mmHg. Tumors exhibited no significant over-recovery trend following UHDR deliveries across multiple initial oxygen tension (pO_2_) ranges (0-10mmHg: normal tissue minus tumor [NT-TU]=0.458, p=0.03; 10-17.5mmHg: NT-TU=1.745, p<0.0001; 17.5+mmHg: NT-TU=0.825, p<0.0001). The magnitude of over-recovery correlated with initial pO_2_ (*ρ*=0.49) and oxygen consumption (*ρ*=0.59), with significant differences in overshoot between ulcerating and non-ulcerating tissue (p=0.02).

**Significance:** These findings are the first recordings of a difference in oxygen recovery kinetics between normal and tumor tissues following UHDR irradiations, with an overshoot response observed at initial oxygen tension levels known to maximize *in vivo* tissue sparing. Future work may focus on measuring vessel dilation transients following UHDR deliveries to assess microvascular origins of responses to radiation and if this is causal in the FLASH effect.

## Introduction

FLASH radiation therapy has the potential to extend the therapeutic window by reducing normal tissue complications while retaining tumoricidal efficacy. One limitation in FLASH research and development is the lack of a clear mechanistic explanation for why the ultra-high dose rate (UHDR) sparing effect occurs in normal tissues relative to tumor tissues, and this limits the ability to optimize it and adapt it to clinically adopted radiotherapy techniques. Numerous hypotheses exist outlining a breadth of possible mechanisms including (i) radical-radical recombination, (ii) differentials in reactive oxygen species (ROS) production, (iii) radical-chemical oxygen depletion, (iv) differential mitochondrial redox or scavenger response changes, and (v) lipid peroxidation, all of which occur immediately or shortly following the radiation pulse sequences to minutes post-irradiation (Thomas *et al*., 2024). On comparatively longer timescales, there are observed differentials in (i) ferroptosis, (ii) immune cell recruitment and infiltration, (iii) gene expression, and (iv) cell death pathways, which could be either downstream effects or causal events implicit in the temporal dose rate requirements needed to elicit FLASH sparing (Vilaplana-Lopera *et al*., 2022; Lu *et al*., 2025; Arrigo *et al*., 2026; Tao *et al*., 2026). To provide *in vivo* data that might evaluate the potential causal mechanism(s), the pre-clinical work here examined FLASH-specific physiological effects occurring after the main radiation chemistry events (sub-second time scale), but before the acute radiobiological phases (hours-days).

Of the proposed radiation chemistry mechanisms that may cause downstream normal tissue FLASH sparing, those related to reactive oxygen species production and radical-radical recombination seem increasingly likely to play a significant role, although it remains important to clarify their specificity to normal versus tumor tissue. Through *in silico*, *in vitro*, and *in vivo* methods, studies evaluating the ROS and radical-radical recombination hypotheses have shown that ultra-high dose rate (UHDR) irradiations elicit a shift in the concentrations of free radicals as evidenced by a lower production of H_2_O_2_ and increased production of solvated electrons, when compared to conventional dose rate irradiations (Montay-Gruel *et al*., 2019; Thomas *et al*., 2024, 2026). The importance of molecular oxygen in radiotherapy cannot be overstated, as its cellular damage-amplifying effects are fundamental to DNA damage fixation, quantified by the oxygen enhancement ratio. Bulk radiolytic oxygen depletion has additionally been proposed as a mechanism for UHDR sparing, whereby the consumption of oxygen at the irradiated site outpaces the rediffusion of oxygen, creating a transiently hypoxic region of tissue (Pratx and Kapp, 2019; Spitz *et al*., 2019; Petersson *et al*., 2020). The transient drop in oxygen tension (pO_2_), termed ΔpO_2_, has been well documented to vary both with dose rate and with initial oxygen concentration (Cao *et al*., 2021; Sunnerberg *et al*., 2023, 2026; Grilj *et al*., 2024; Hunter *et al*., 2026). Cao et al. (Cao *et al*., 2021) concluded that between tissue types (skin and tumor), oxygen consumption values differ, with ΔpO_2_ normalized by dose in Gy (g_O2_) being significantly higher in normal tissues than in tumors.

In homeostatic tissue, baseline tissue oxygen tension is reflective of the balance between oxygen delivery and oxygen consumption (Carreau *et al*., 2011), with perturbations to this balance modulated by vasomotor processes that alter tissue perfusion (Cracowski and Roustit, 2020). Changes in local microvasculature dynamics, or vascular tone, which modulate perfusion, are driven by a number of sensing mechanisms, including myogenic (pressure changes) (Bayliss, 1902; Davis and Hill, 1999), metabolic (Berne, 1963; Clifford and Hellsten, 2004), shear stress (Koller and Kaley, 1995; Muller, Chilian and Davis, 1997; Pyke and Tschakovsky, 2005; Davis *et al*., 2023; Lim and Harraz, 2024), conduction (Segal and Duling, 1986; Bagher and Segal, 2011; Lim and Harraz, 2024), and molecular oxygen tension (Duling, 1972; Ellsworth *et al*., 2009; Jackson, 2016). These various sensing mechanisms initiate vasodilation and vasoconstriction of the arterioles, directly affecting downstream blood flow to the tissue they supply. In response to step-like perturbations to blood pressure or oxygen tension, active processes governing microvascular tone have been recorded, illustrating that these sensing mechanisms respond within seconds (Duling, 1972; D’Angelo, Davis and Meininger, 1997; Jackson, 2020; Davis *et al*., 2023).

Investigations into endothelial cell and vascular dynamics following UHDR irradiations have been performed on conventional damage-progression timescales, generally on the order of 24 hours to months post-irradiation (Montay-Gruel *et al*., 2019; Allen *et al*., 2020; Limoli and Vozenin, 2023; Demidov *et al*., 2026). Studies evaluating the effects of radiotherapy on endothelial cells, both *in vitro* and *in vivo,* have shown marked changes on the seconds-to-minute(s) timescales with regard to endothelial cell physiological sensing. Within minutes of irradiation, elevations in cytosolic free Ca^2+^ released from epithelial cells *in vitro* (Todd and Mikkelsen, 1994), DNA damage as indicated by *γ*H2AX assays both *in vitro* and *in vivo* (Rogakou *et al*., 1998), and nuclei-independent elevations in ceramide (indicative DNA-independent apoptotic pathway signaling) have been observed as precursors of endothelial cell damage (*The Journal of Experimental Medicine*, 1994). On relatively extended timescales, early damage to endothelial cells has been shown to manifest between 4 and 24 hours post-irradiation (Peña, Fuks and Kolesnick, 2000; Paris *et al*., 2001; Guipaud *et al*., 2025), with reductions in vascular density paired with increases in epidermal thickness observed after conventional dose rate and, to a lesser extent, UHDR radiation deliveries (Demidov *et al*., 2026).

While substantial research has examined the magnitude of UHDR irradiation-induced oxygen depletion, there has been less focus on the recovery period, the post-recovery period, and the microvascular dynamics induced. However, observations of an over-recovery phenomenon exist and have been illustrated in reported oxygen traces (Cao *et al*., 2021; El Khatib *et al*., 2022; Van Slyke *et al*., 2022; Sunnerberg *et al*., 2023, 2026; Grilj *et al*., 2024; Hunter *et al*., 2026) to varying degrees. Although visible in published figures, an overshoot in pO_2_ following a UHDR delivery has not been systematically examined. Perhaps most importantly, the known differences in vascular reactivity between tumors and normal tissue could be an additional driver of the dose-rate-dependent differential response of these tissues, which is a known hallmark of the FLASH effect (Cao *et al*., 2021; Van Slyke *et al*., 2022). In this study, we document and quantify the first systematic observations of an oxygen tension overshoot following UHDR radiotherapy, characteristic of a hyperemic response, in normal tissue and compare it with tumor tissue.

## Methods

### Irradiation Delivery

Irradiation was performed using an IntraOp Mobetron linear accelerator with FLASH IQ (IntraOp, Sunnyvale, CA). All oxygen depletions analyzed were elicited by the delivery of 25 Gy using 9 MeV electrons, verified prior to treatment using a flashDiamond detector (PTW, Freiburg, Germany) (Tessonnier *et al*., 2024). The number of delivered pulses was verified via pulse counting using the beam-current transformers (BCTs) installed into the head of the Mobetron. All samples were irradiated with a pulse repetition frequency (PRF) of 90 Hz at a source-to-surface distance (SSD) of 37 cm and a field size of 1.6 cm. Illustration of the irradiation setup is shown in Figure 1, with delivery parameters shown in Table 1.

**Figure 1:**
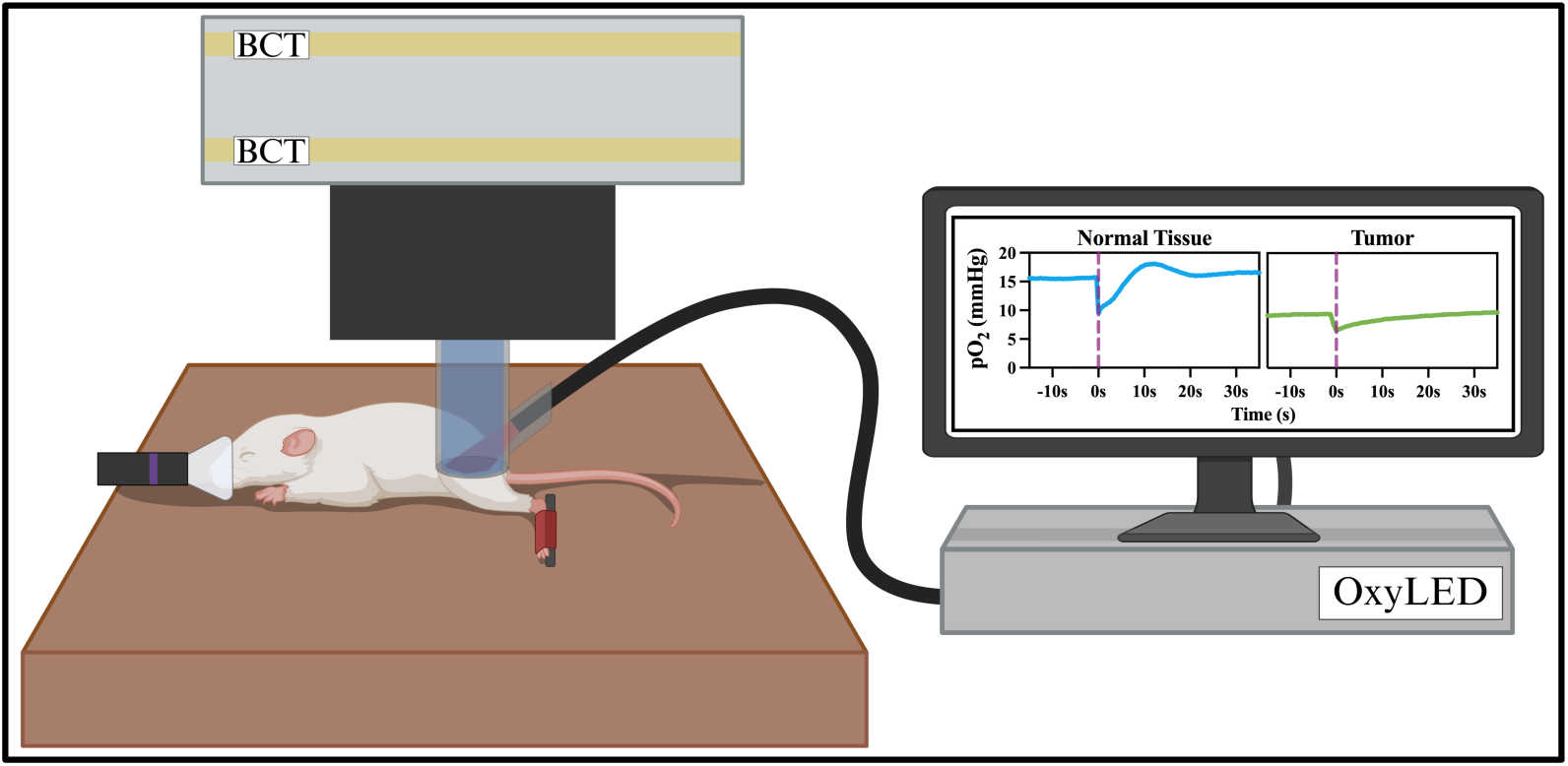
Irradiation setup including oxygen sensing fiber positioned in a 3D-printed cone, held at 45 degrees to the normal so as to focus on the surface of the irradiated tissue, and held outside the radiation field. The BCTs inside the linac provided triggering to the pulses. The OxyLED fiber system and computer were positioned 1 m away from the irradiation setup.

**Table 1:** Delivery parameters for processed datasets.

| **Cohort** | **With Toxicity Scores** | **Without Scores** |
|---|---|---|
| **SSD (cm)** | 37 | 37 |
| **Dose (Gy)** | 25 | 25 |
| **PRF (Hz)** | 90 | 90 |
| **No. Pulses** | 10 | 9 |
| **Pulse Width (μs)** | 3.2 | 3.7 |
| **Mean Dose Rate (Gy/s)** | 248 | 281 |
| **Instantaneous Dose Rate (Gy/s)** | 7.76 × 10<sup>5</sup> | 7.53 × 10<sup>5</sup> |

### *In Vivo* Oximetry

All samples analyzed consisted of tissue oxygen measurements obtained through the use of the phosphorescent probe Oxyphor PdG4 (Oxyphor LLC, Philadelphia, PA). For mice with normal tissue measurements only, 50 *μ*L of 200 *μ*M solution of Oxyphor PdG4 in water was administered via retro-orbital injection 1 hour prior to irradiation. For tumor-bearing mice, 50 *μ*L of 200 *μ*M Oxyphor PdG4 in water was administered via retro-orbital injection 24 hours prior to irradiation, to take advantage of a well-characterized enhanced permeability and retention effect (MacEwan, Callahan and Chilkoti, 2010; Esipova *et al*., 2011), and mitigate the influence of PdG4 deposited within normal tissues surrounding the tumor.

Oxygen measurements were taken prior to and during irradiation using the OxyLED phosphorimeter system (Oxyphor LLC, Philadelphia, PA) as described by Hunter et al. (Hunter *et al*., 2026). Phosphorescence measurements were performed with a sampling rate of 10 Hz, allowing for recording of the initial drop in *in vivo* pO_2_ following irradiation and the subsequent recovery back to a baseline pO_2_.

### Oximetry Data Processing

In all samples, there was a slow baseline trend and a rapid transient linked to the irradiation in the oxygenation patterns (Clark *et al*., 2025). To isolate the radiation-induced oxygen depletion curve, the gradually varying background oxygenation pattern was first removed through an asymmetrically reweighted penalized least-squares (arPLS) function as described by Baek et al. (Baek *et al*., 2014), which was fit to data points immediately prior to the radiolytic depletion of oxygen and points following recovery. The temporally detrended recovery curve (Figure 2) was then used for all subsequent temporal line fitting and recovery calculation tasks, while initial pO_2_ and the pO_2_ differential post-irradiation (ΔpO_2_) were obtained from the original data (Figure 2). The recovery time was calculated as the point at which the slope of a fitted line to the normalized data reached 0.01 mmHg/s.

**Figure 2:**
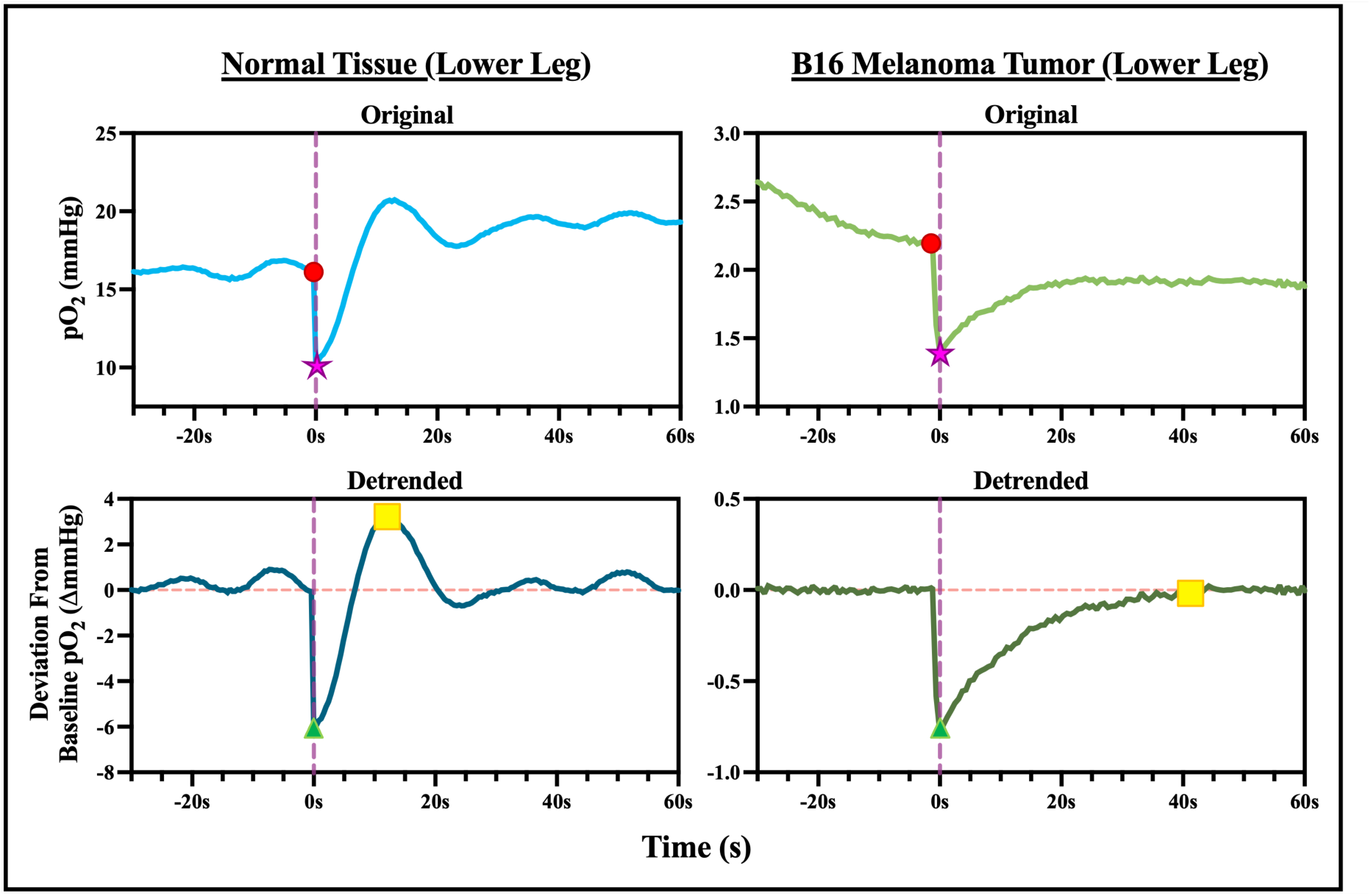
Sample original and detrended pO_2_ recordings. Original data (top row), with increasing (normal tissue) and decreasing (tumor) baseline oxygen trends. Initial pO_2_ (pO_2_(0)) calculation point shown as a red circle. pO_2_ post-irradiation (pO_2tr_) point shown as a pink star. arPLS-detrended data (bottom row) centered at 0 with deviations from baseline indicated on the y-axis. pO_2_ depletion time following irradiation (*Δ*pO_2t_) shown as a green triangle, overshoot pO_2_ shown as a yellow square.

All recovery measurements were fit to an equation consisting of a damped oscillatory cosine wave, representing vasoreactivity, and an exponential recovery typical of diffusion from the capillaries, of which a general form is shown in Eq 1.

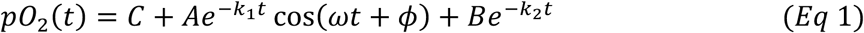

Two key boundary conditions were introduced to reduce the number of free parameters in Eq 1:

1. The recovery curve fit should be bound to the first pO_2_ measurement post radiation delivery, at the trough (pO_2tr_). Constraining the equation when t = 0 to this value yields Eq 2 and Eq 3.

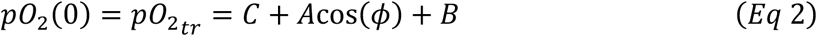

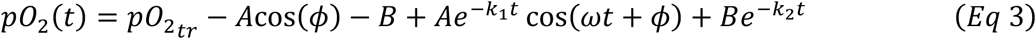

1. The point to which the normalized recovery curve will converge at t → ∞ is 0, indicating the assumption that oxygen tension will return to baseline conditions as adjusted by the arPLS model. Applying this to Eq 3 yields Eq 4 and Eq 5.

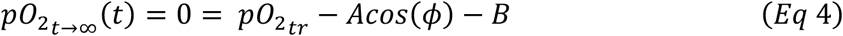

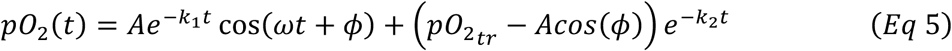

These assumptions yield an equation with five free parameters [A, k_1_, ω, **φ**, k_2_] and one known parameter [pO_2tr_] per curve. Eq 5 was fit to all data starting from pO_2_(0) = pO_2tr_ to t=60 s or until the end of the recorded oxygen measurements.

Under the same assumptions, recovery curves were additionally fit to a second-order exponential plateau function of a general form shown in Eq 6, with assumptions included in Eq 7 – Eq 10.

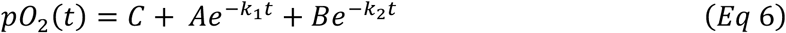

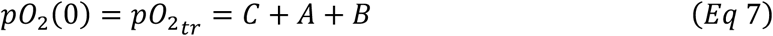

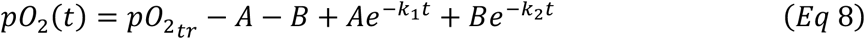

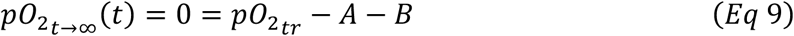

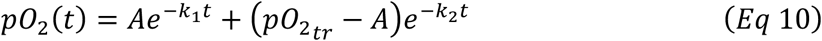

Eq 10 consists of three free parameters [A, k_1_, k_2_] and one known parameter [pO_2tr_]. Eq 10 was fit to all data starting from pO_2_(0) = pO_2tr_ to t = 60 s. It is important to note that Eq 5 reduces to Eq 10 when **φ** and ω = 0.

### Statistical Analysis

Statistical analyses were performed in R version 4.4.2 and GraphPad Prism version 11.0.0. Comparisons between normal tissue and tumor fit parameters (A, k_1_, k_2_, ω) and oxygen dynamics measurements (overshoot and recovery time) were performed using generalized least squares models with tissue type (normal tissue or tumor) and initial pO_2_ (pO_2_(0)) as fixed effects (modeled either binned or as a continuous second-order polynomial). Separate residual variances per tissue type were calculated so as not to assume equal variance between groups. Tissue dependence and pO_2_(0) dependence were analyzed via nested likelihood ratio tests. Removing both the tissue main effect and the tissue × pO_2_(0) interaction tested for tissue-dependent differences at any pO_2_(0) level. Removing just the interaction tested whether the differences in tissue effects were driven by pO_2_(0).

For visualization, samples were binned by pO_2_(0) into 0-10, 10-17.5, and 17.5+ mmHg cohorts. Within-bin differences were tested assuming unequal variances, with a Holm-Bonferroni correction applied to p-values.

Comparisons of fit parameters and observations between ulcerating and non-ulcerating cohorts were performed using two-tailed Mann-Whitney U tests with a significance level of α = 0.05. A Spearman rank correlation coefficient matrix was generated using GraphPad Prism under the assumption that the data compared was not normally distributed.

Goodness of model fit (R^2^) between damped sinusoidal and second-order exponential recovery curves was compared via Wilcoxon signed-rank tests. A paired statistical test was chosen as a comparison was made between competing models fit to the same data. Comparisons between tissue types within models were performed by Mann-Whitney U tests. Multiple comparison p-values were adjusted using the Holm-Bonferroni correction. All tests were two-tailed, and values are reported as mean ± standard deviation.

### Animal Use and Data Inclusion Criteria

All experiments carried out within this work complied with the local Institutional Animal Care and Use Committee (IACUC). A total of 174 UHDR deliveries were analyzed, consisting of 100 deliveries to normal tissue and 74 deliveries to tumors (B16). Tumors were grown from 200,000 cells suspended in growth media and injected into the lower left leg subcutaneous space. Of the normal tissue samples, 42 had associated skin toxicity scores as previously reported (Hunter *et al*., 2026). Samples were removed in the event of overfitting or parameter saturation (*k*_1_ ≥ 10, *k*_2_ ≥ 10, *ω* ≥ 1). In total, 140 samples met inclusion criteria, consisting of 80 from normal tissue and 60 from tumors. Thirty three samples with associated skin toxicity scores met the inclusion criteria.

### Baseline Oxygen Modulation Methods

All normal tissue samples were taken with isoflurane as the anesthetic agent, with 32 samples obtained via mixture with 21% oxygen, 33 with 100% oxygen, 8 with carbogen (95% oxygen, 5% CO_2_), and 7 under 21% oxygen with partial ligation of the leg. All tumor samples were additionally taken with isoflurane as the anesthetic agent, with 29 samples obtained with 21% oxygen and 31 with 100% oxygen breathing.

## Results

### Comparison of Damped Sinusoidal and Second-Order Exponential Recovery Curve Fits

Statistically significant differences in the quality of model fit were observed between the damped sinusoidal and exponential recovery curves within normal tissues (NT, p<0.0001, sinusoidal R^2^=0.98±0.02, exponential R^2^=0.79±0.18) and within tumor tissue (TU, p<0.001, sinusoidal R^2^=0.97±0.04, exponential R^2^=0.96±0.05). Significant differences were found between normal tissue and tumor recovery curve R^2^ values when fit to a second-order exponential recovery curve (Eq 10, p<0.0001). Statistically significant differences were observed between NT and TU recovery curve R^2^ values when fit to the damped sinusoidal function (p=0.013).

### Analysis of pO_2_(0) Binned Damped Sinusoidal Recovery Curve Fit Parameters

Significantly higher increases in pO_2_ akin to an overshoot were observed in normal tissue when compared to tumors across 0-10 mmHg (Table 2, Figure 3A, p=0.03), 10-17.5 mmHg (Table 2, Figure 3A, p<0.0001), and 17.5+ mmHg (Table 2, Figure 3A, p<0.0001). Statistically significant differences were observed in the value of parameter A between NT and TU at pO_2_(0) bins of 0-10 mmHg (Table 2, Figure 3B, p<0.001), 10-17.5 mmHg (Table 2, Figure 3B, p<0.0001), and 17.5+ mmHg (Table 2, Figure 3B, p<0.0001), indicating a greater oscillatory amplitude in normal tissue than in tumors across all three pO_2_(0) bins.

**Figure 3:**
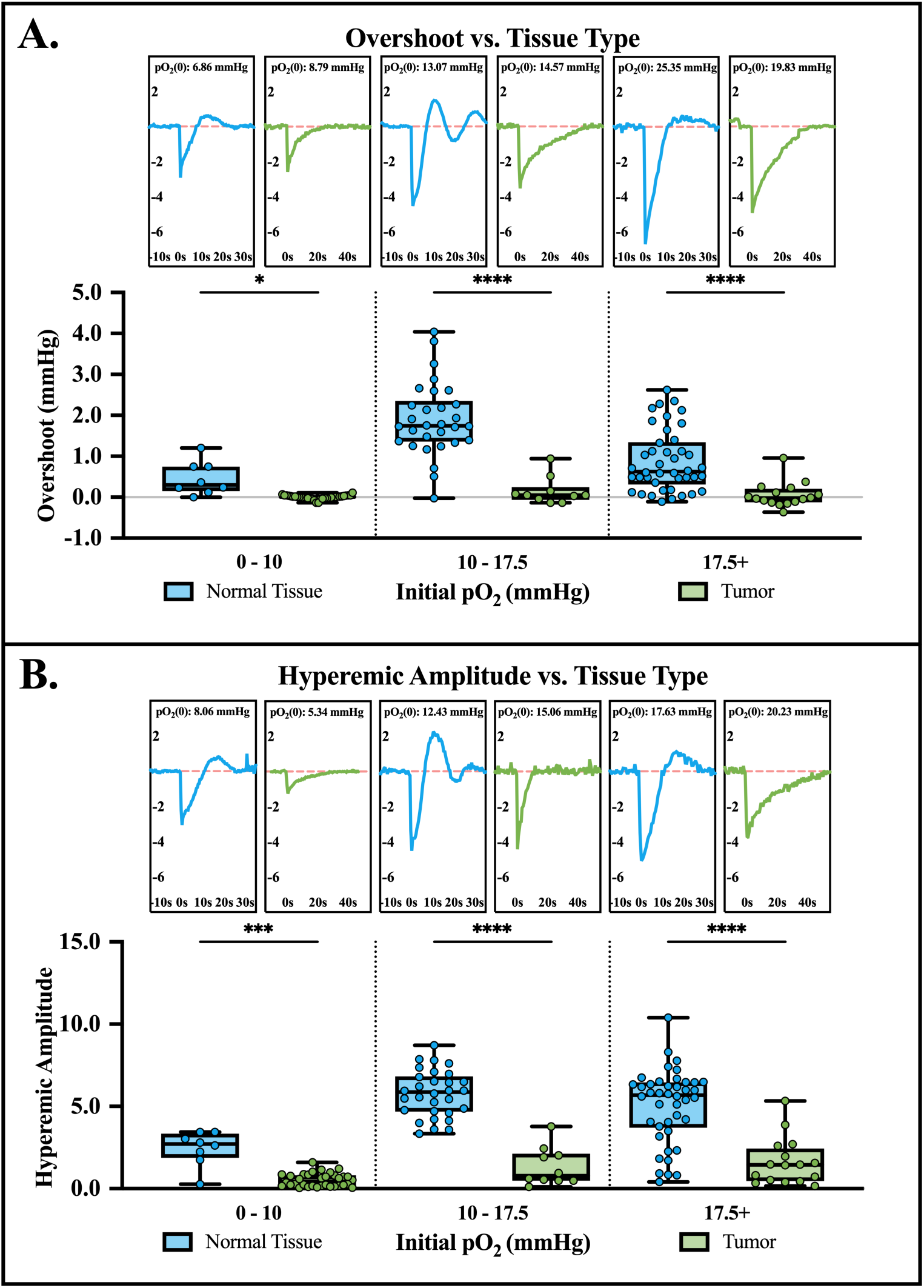
A) Comparison of pO_2_ overshoot following delivery between normal tissue (blue) and B16 tumors (green), binned by pO_2_(0). Significant differences are observed between normal tissue and B16 tumors across 0-10 mmHg (p=0.0304), 10-17.5 mmHg (p<0.0001), and 17.5+ mmHg (p<0.0001). B) Comparison of the absolute value of damped sinusoidal recovery parameter A between normal tissue (blue) and B16 tumors (green), binned by pO_2_(0). Select recovery curves shown above boxplots are taken from pulses with overshoot or parameter A values at the mean of the respective pO_2_(0) range below. Significant differences were observed between normal tissue and B16 tumors across 0-10 mmHg (p<0.001), 10-17.5 mmHg (p<0.0001), and 17.5+ mmHg (p<0.0001).

**Table 2:**
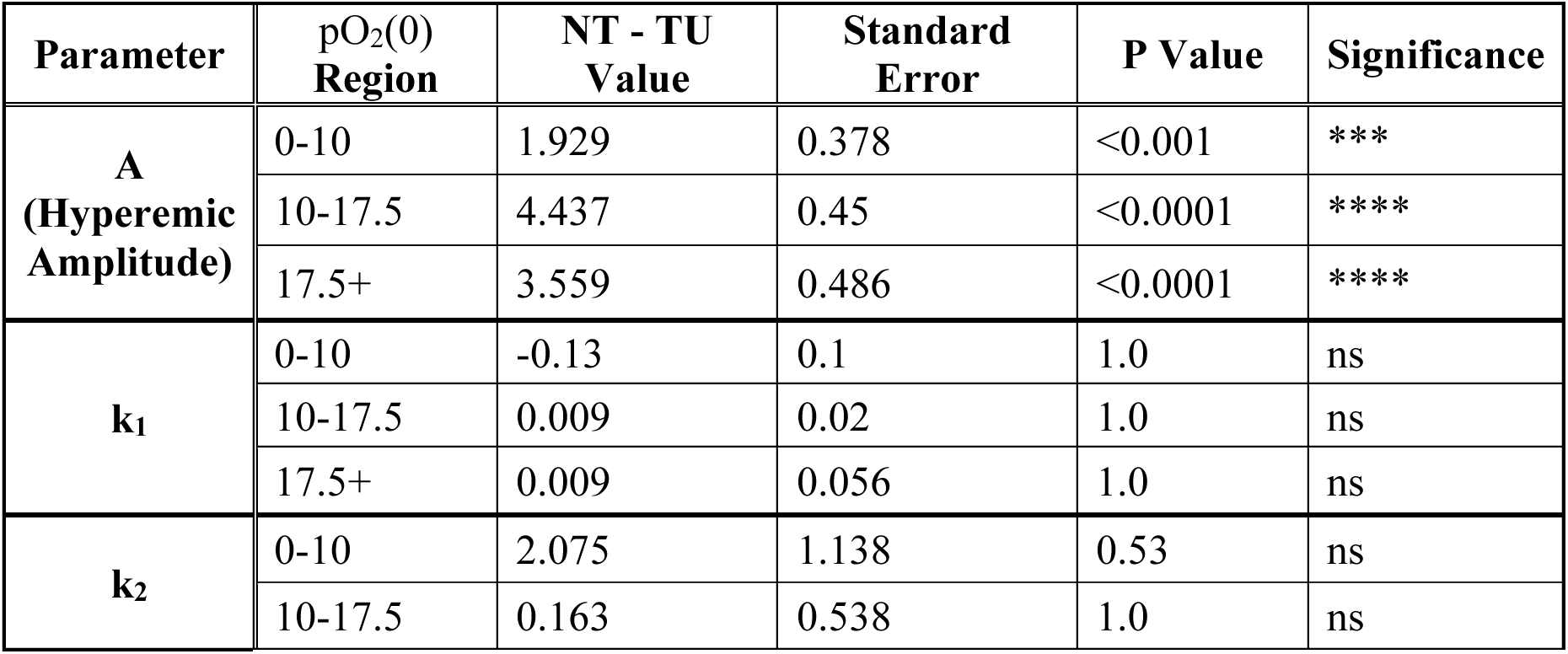
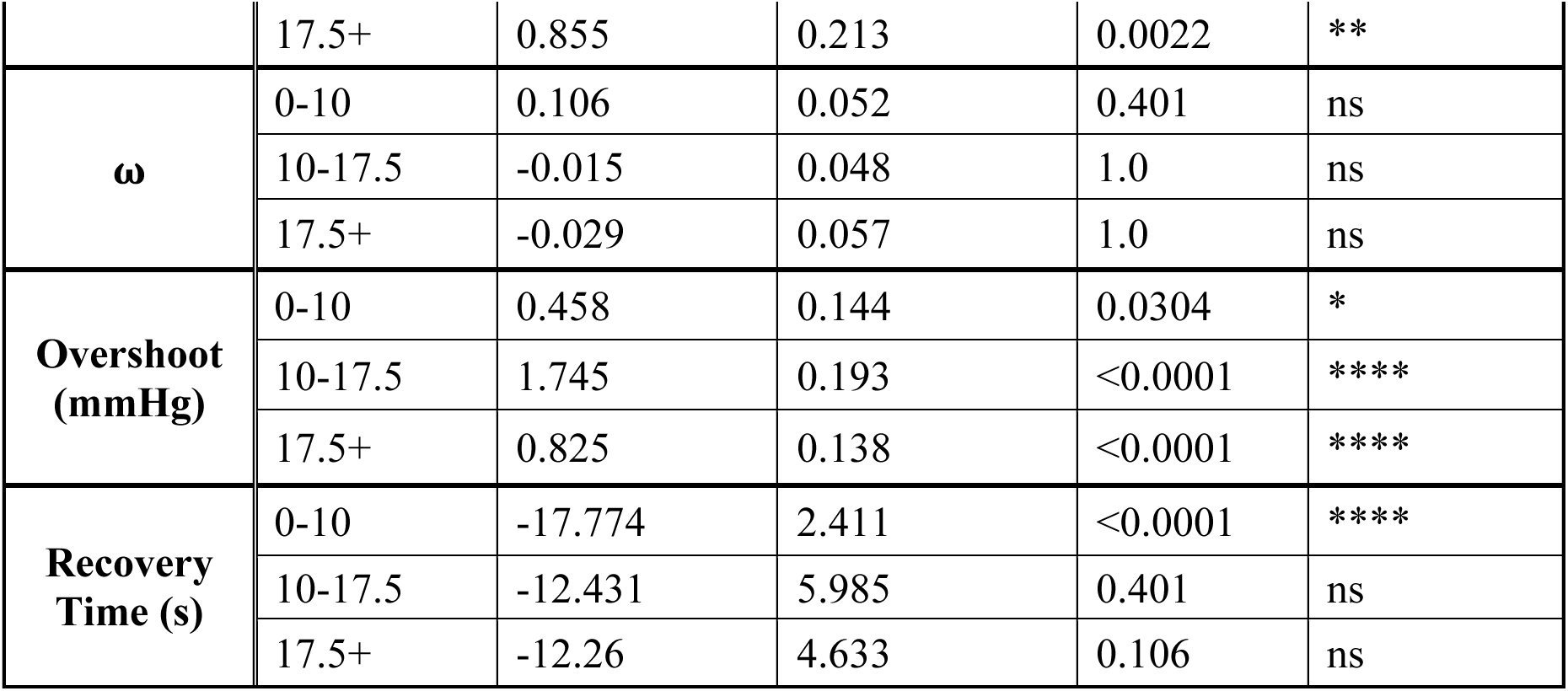
Fitted parameter comparison between normal tissue (NT) and B16 tumor (TU) for a damped sinusoidal recovery curve.

No statistically significant differences were observed in the value of parameter k_1_ at pO_2_(0) bins of 0-10 mmHg (Table 2, Figure 4A, p=1.0), 10-17.5 mmHg (Table 2, Figure 4A, p=1.0), and 17.5+ mmHg (Table 2, Figure 4A, p=1.0). For the parameter k_2_, no statistically significant differences between NT and TU were observed for pO_2_(0) bins of 0-10 mmHg (Table 2, Figure 4B, p=0.53) and 10-17.5 mmHg (Table 2, Figure 4B, p=1.0), though significance was observed at 17.5+ mmHg (Table 2, Figure 4B, p=0.0022). No statistically significant difference was observed in ω in binned pO_2_(0) ranges of 0-10 mmHg (Table 2, Figure 4C, p=0.40), 10-17.5 mmHg (Table 2, Figure 4C, p=1.0), and 17.5+ mmHg (Table 2, Figure 4C, p=1.0). While large differences in mean recovery times were present between normal tissue and tumors across pO_2_(0) bins, significant differences were only observed at a pO_2_(0) of 0-10 mmHg (Table 2, Figure 4D, p<0.0001).

**Figure 4:**
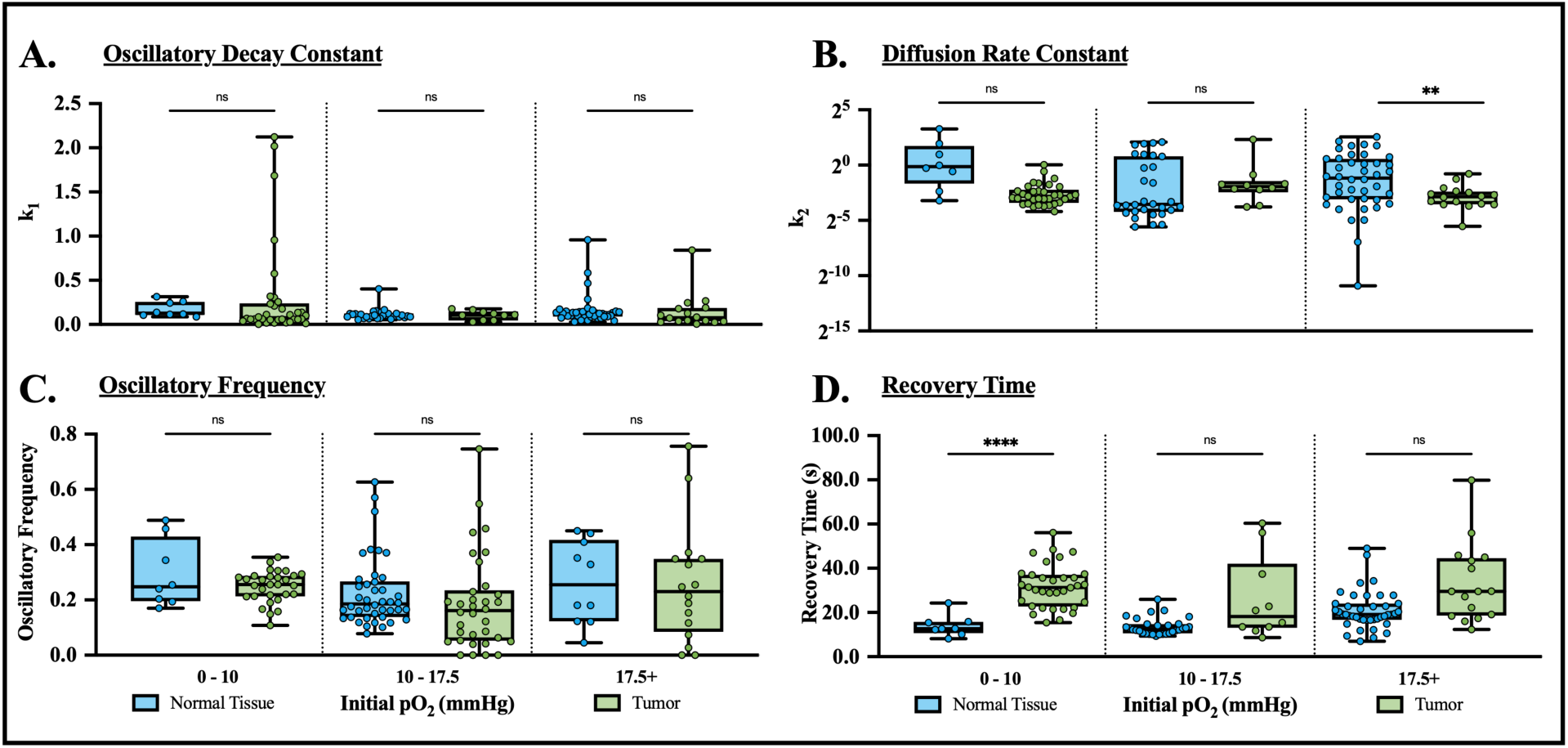
Parameter value comparisons binned by pO_2_(0) between normal tissue (blue) and B16 tumors (green). A) No differences were observed in the value of k_1_ between normal tissue and B16 tumors across all pO_2_(0) bins. B) For the parameter k_2_ (log_2_ scale), significant differences between tissue types were observed in the 17.5+ mmHg bin (p=0.0022), with no differences observed across the remaining bins. C) No differences were observed between tissue types across all pO_2_(0) bins for the parameter ω. D) Significant differences were observed in recovery time between normal tissue and B16 tumors in the pO_2_(0) bin of 0-10 mmHg (p<0.0001) and no differences were observed in the remaining bins.

### Analysis of Continuous pO_2_(0) Controlled Damped Sinusoidal Recovery Curve Fit Parameters

Parameter A and overshoot were both found to vary strongly with tissue type (Table 3, p<0.0001), with the difference significantly influenced by pO_2_(0) (Table 3, p<0.0001 and p=0.0002, respectively), with normal tissue demonstrating larger pO_2_ overshooting following delivery than comparable tumors. Recovery time also showed strong tissue variation (Table 3, p<0.0001), with a likely dependence on pO_2_(0), and tumors overall demonstrated longer recovery times (Table 3). Parameter k_2_ was found to vary between tissue types (Table 3, p=0.00266), though it was not significantly influenced by pO_2_(0) (Table 3, p=0.56). ω and k_1_ did not differ significantly between tissue types (Table 3, p=0.0572 & p=0.357), with ω possibly showing variation with pO_2_(0) (Table 3, p=0.03).

**Table 3:** Fitted parameter comparison with pO_2_(0) modeled as a continuous second-order polynomial, testing removal of the tissue main effect and the tissue × pO_2_(0) interaction. P Value Between Tissue Types indicates whether tissue type significantly improves the quality of fit via likelihood ratio tests comparing models with and without tissue type as parameter. pO_2_(0) Dependence indicates whether the size of tissue differences changes with pO_2_(0).

| **Parameter** | **P Value Between Tissue Types** | **Sig.** | **P Value pO<sub>2</sub>(0) Dependence** | **Sig.** |
|---|---|---|---|---|
| **A (Hyperemic Amplitude)** | <0.0001 | **** | <0.0001 | **** |
| **ω** | 0.0572 | ns | 0.0302 | * |
| **k<sub>1</sub>** | 0.357 | ns | 0.515 | ns |
| **k<sub>2</sub>** | 0.00266 | ** | 0.56 | ns |
| **Overshoot (mmHg)** | <0.0001 | **** | 0.000199 | *** |
| **Recovery Time (s)** | <0.0001 | **** | 0.0107 | * |

### Comparison of Oxygen Dependence and Overshooting in Skin Toxicity Scores

Of the samples with associated skin toxicity scores, significant differences in pO_2_(0), g_O2_, and overshoot pO_2_ between ulcerating and non-ulcerating samples were observed (Figure 5A, 5B, 5C, p=0.0044, p=0.0106, p=0.0202). Significant correlations were observed between pO_2_(0) and g_O2_, g_O2_ and overshoot pO_2_, and overshoot pO_2_ and pO_2_(0) (Figure 5D, all p<0.01).

**Figure 5:**
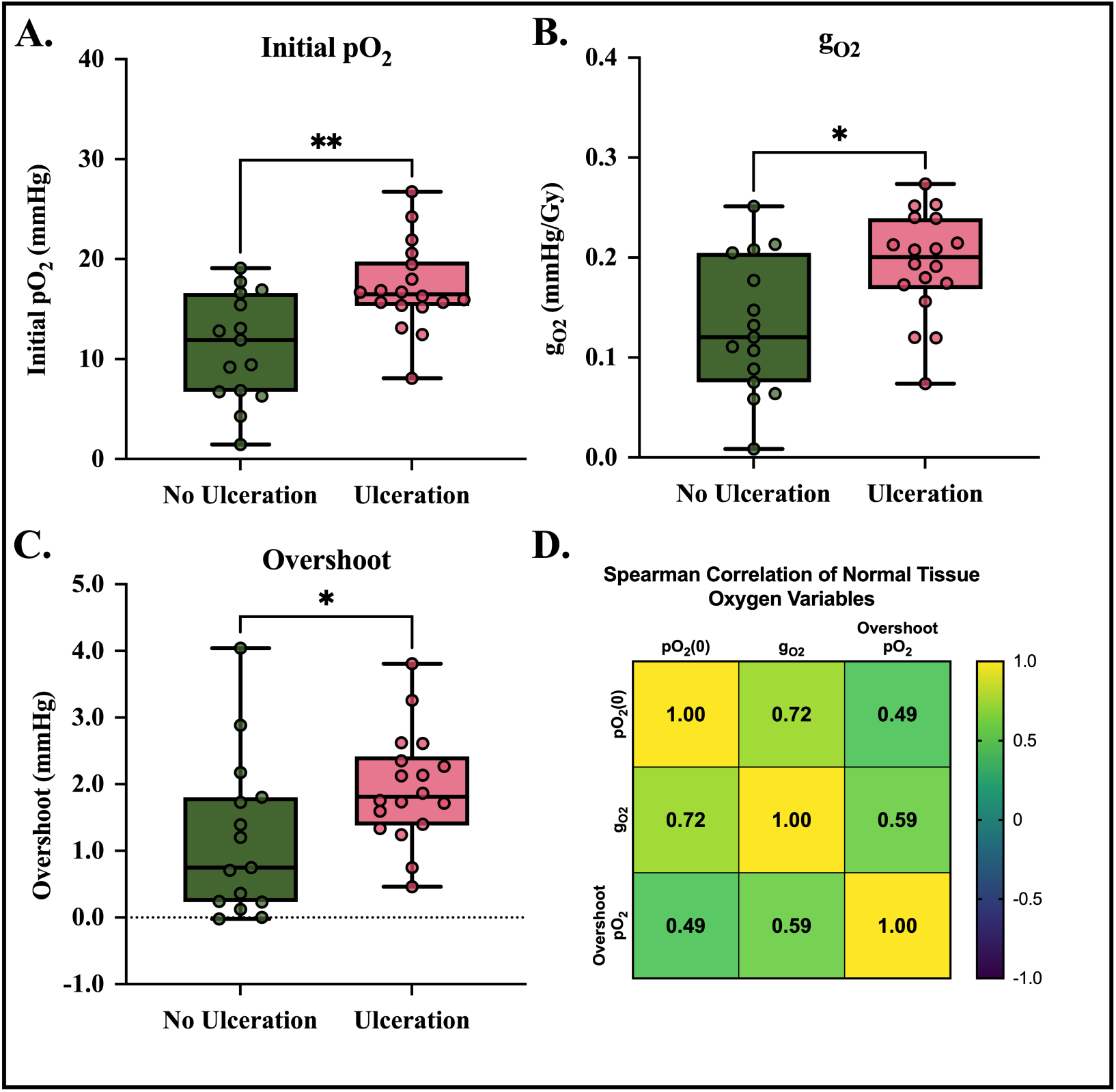
Comparison of samples with associated normal tissue skin toxicity scores, no ulceration (green) against ulceration (pink). A) pO_2_(0) comparison between non-ulcerating and ulcerating tissue (p=0.0044). B) g_O2_ comparison between non-ulcerating and ulcerating tissue (p=0.0106). C) Overshoot pO_2_ comparison between non-ulcerating and ulcerating tissue (p=0.0202). D) Spearman correlation matrix showing correlation between pO_2_(0) and g_O2_, and g_O2_ and overshoot pO_2_.

## Discussion

This study presents the first evidence of an immediate autoregulatory effect in tissue pO_2_ following the delivery of radiation under UHDR conditions, an effect that is absent in tumor tissue across multiple baseline oxygen conditions (Figure 3, Tables 2 & 3). This autoregulatory effect presents as an “overshoot” in tissue pO_2_ following the reoxygenation stage, which quickly returns to a baseline oxygenation level. To model this behavior, a damped sinusoidal component was added to an increasing exponential plateau function, and this damped sinusoidal component proved necessary to effectively model the recovery of normal tissue, with R^2^ falling from 0.98±0.02 to 0.79±0.18 in its absence. Tumor tissues were modeled nearly equivalently with or without the inclusion of an oscillatory component, indicating that the predominant method of reoxygenation may be through passive diffusion. The magnitude of this oscillatory component (termed hyperemic amplitude) was significantly higher in normal tissue than in the comparable tumor tissue across all three pO_2_ bins, and when pO_2_(0) was assumed continuous and modeled using a second-order polynomial. Overall, this indicated that an overshoot in pO_2_, akin to an autoregulatory hyperemic response, was predominantly present in normal tissues and absent in the tumor line analyzed. The overshoot was found to have a statistically significant dependence on pO_2_(0), with a peak overshoot observed within the pO_2_(0) range previously found to be optimal for UHDR normal tissue sparing (Hunter *et al*., 2026).

The oscillatory trends observed in normal tissue oxygen recovery appear to resemble those apparent in vascular regulation. Several responses operate on timescales similar to, or even identical to, the trends and timescales discussed herein. Skin arterioles exhibit a myogenic response to changes in intraluminal pressure, causing these vessels to either dilate or contract (Johnson, 1989; Davis and Hill, 1999). Changes in vessel diameter within arterioles are governed by actions from vascular smooth muscle cells, which sense changes in pressure in the vessel wall (Jewell, 1977). It is unlikely that a myogenic response is initiating an active recovery process, as radiation is not believed to explicitly cause an acute change in blood pressure during treatment. Although not evaluated here, the suppression of an overshoot in pO_2_ following a UHDR delivery at low oxygen tensions (< 10 mmHg) may be caused by overdilation of the existing vasculature (Duling, 1972; Jackson, 2016), eliminating a possible dilatory response to UHDR irradiation. By extension, the moderately hypoxic, yet maximally tissue-sparing, pO_2_ region of 10-17.5 mmHg may exist within a medium where baseline vascular tone enables either vasodilation or constriction in response to an external stimulus, provided that the change in the magnitude of the stimulus (with pO_2_ measured within this study) is sufficiently large. However, myogenic processes likely govern the extent to which vasculature may continue to dilate or constrict in response to an external stimulus that may be induced by a UHDR electron beam. Furthermore, similar recoveries, both in relative magnitude and time, were observed in microvascular resistance following an impulse pressure stimulus as summarized by Borgström et al. in 1982 (Borgström, Grände and Mellander, 1982). While that study did not measure tissue pO_2_ following a radiotherapy treatment, recovery trends for the respective phenomena appear visually similar and may warrant further investigation.

Myogenic properties may play a role in the reduction of an overshoot across all tumor pO_2_ groups analyzed (Tables 2 & 3, Figure 3), as tumor physiology is known to possess dysregulated angiogenic signaling mechanisms (Martin, Seano and Jain, 2019; Subudhi, Lee and Jain, 2026). These mechanisms lead to the development and proliferation of leaky, dilated, and dense microvasculature paired with improper lymphatic network formation that is unable to maintain homeostatic tissue pressure (Hagendoorn *et al*., 2006). Spontaneous tumors in pre-clinical murine models have additionally been observed to compress vasculature, both within and surrounding the tumor, limiting the ability for these vessels to properly detect pressure-based signaling changes (Hagendoorn *et al*., 2006). Typically, structural support for vessels is in part provided by pericytes, which help increase contractility. However, in tumors, these cells exist in a microenvironment with dysregulated signaling pathways, limiting pericyte functionality (Jiang *et al*., 2023). Additionally, pericytes have been shown to separate from the endothelium, leading to a suppression of vasodilatory action (Meng *et al*., 2021; Jiang *et al*., 2023). It therefore may be that the absence of an observed autoregulatory response, as indicated by the absence of an overshoot in tissue pO_2_ in the tumor arm, is due to a dysregulation in myogenic response. The chief counterargument to this point is that a myogenic response in the vasculature has not been observed during physical delivery of radiotherapy treatments, nor have changes in local blood pressure.

Additional pathways governing vascular tone responses to local perturbations or changes near or within the microvasculature also function on timescales relevant to those evaluated here. One such group of pathways encompasses oxygen-sensing vasodilators and their downstream signaling effects. In response to decreases in local oxygen partial pressure, erythrocytes have been shown to release both adenosine triphosphate (ATP) (Sprague and Ellsworth, 2012; Ellsworth, Ellis and Sprague, 2016) and nitric oxide (NO) (Buerk, 2007) through the unbinding of hemoglobin-bound O_2_. Following its release from erythrocytes into plasma, ATP binds to purinergic receptors on the surface of endothelial cells, which then, through signal conduction, induce dilation of upstream arterioles, a process known to cross capillary beds (Ellsworth, Ellis and Sprague, 2016). On its own, ATP release in response to changes in local oxygen tension may provide the mechanism by which UHDR radiotherapy deliveries induce an apparent active recovery process of oxygen in normal tissues due to the pronounced drop in pO_2_ following these deliveries. If this is the case, then vasoreactivity to radiotherapy-induced stimuli may depend on dose rate, dose, and initial oxygen tension, provided that the rate of oxygen consumption exceeds the passive rate of oxygen diffusion into the irradiated area, the bulk oxygen depletion exceeds a sensory threshold, and the initial tissue oxygen tension is held to a level at which perturbations pass the sensory threshold.

In addition to oxygen, NO also acts as a vasodilator in response to changes in oxygen tension, and investigations into the effects of UHDR radiotherapy deliveries on the activity of endothelial nitric oxide synthase (eNOS) have been reported. In 2020, Allen et al. reported significant differences in vasodilation and eNOS activity between UHDR and conventional dose rate irradiations in the murine neurovascular model. However, statistically significant differences in vascular volume were not observed at the 24-hour post-irradiation mark, with differences manifesting in the 1-week post-irradiation cohort (inflammation at conventional dose rates, no statistical differences between control and UHDR cohorts). Allen et al. also found no additional activity of vascular eNOS in the brain 1-week post-irradiation, indicating a reduction in the synthesis of nitric oxide (NO), a vasodilator (Allen *et al*., 2020). Notably, this experiment analyzed effects occurring at substantially longer timescales than those studied here. However, NO depletion may occur on the timescales relevant to our observations. *In silico* findings, through both compartmental and Monte Carlo simulation modeling, have suggested that local NO consumption (or depletion) may occur following the delivery of a UHDR pulsed beam, perturbing the local vasodilatory environment (Wardman, 2020, 2024; Rabeya, Meesungnoen and Jay-Gerin, 2025). The recovery of NO following depletion may set into effect an appropriate vascular response, which may lead to the observations presented herein.

## Conclusion

This study demonstrated an apparent overshoot (hyperemic amplitude) in tissue oxygen tension following UHDR-induced oxygen depletion in the murine model, an effect that appears significantly different, suppressed, or absent in the tumor line evaluated. When fit to exponential recovery functions with and without an oscillatory component, indicative of an active recovery process, oxygen recovery curves in normal tissues resembled an underdamped system, and fit variance was poorly described without an oscillatory component. Tumor recovery curves were fit nearly equivalently between models with or without an active component. Significant differences were observed between normal and tumor tissue in terms of recovery time, with tumors generally having longer recovery times.

These findings suggest that normal tissues and tumors may exhibit differences in oxygen recovery kinetics following UHDR deliveries and that these differences may be driven by an active reoxygenation component, which would be consistent with known microvascular response mechanisms. Given the underdamped oxygen recovery trend, the endothelial cells forming the vasculature within the irradiated site may be playing a role in governing the observed effects, as the absence of these effects in tumors may reflect the known ill-formed microvasculature of the tumor microenvironment. It is important to note that no exploration of erythrocyte or vascular kinetics, or secondary methods of perfusion analysis, was performed in this study, and that future investigations into direct measurement of vasoreactivity during a UHDR beam could determine if there is a causal component to FLASH in this observation.

## Acknowledgements

This work has been partially supported by NIH grants U01 CA260446 and R01 CA271330 and the Dartmouth PhD Innovation Program. The work also used resources of the Dartmouth Cancer Center Imaging and Irradiation Shared Services through grant P30 CA023108. We thank Dr. Sergei Vinogradov (Department of Biochemistry and Biophysics, University of Pennsylvania) for useful discussion.

## Data Availability

Data supporting these findings are available from the corresponding author(s) upon reasonable request.

